# High-throughput sequencing of a *Spiraea cantoniensis* plant naturally infected with plum pox virus: genome, intra-host diversity and phylogenetic relationships

**DOI:** 10.64898/2026.12.09.771584

**Authors:** Damián Piglionico, Vanesa Lucero, Roberto Farrando, Diana Marini

## Abstract

Plum pox virus (PPV), the agent of sharka, was reported in 2021 in a naturally infected *Spiraea cantoniensis* ‘Lanceata’ (“Bridal Crown”) plant at Rama Caída, in the quarantine area of San Rafael, Mendoza, Argentina. It was the first natural infection of a woody host outside the genus *Prunus*, but only a short fragment of the coat protein gene was characterized. Here, total RNA from the same plant, sampled in March 2026, was analysed by high-throughput sequencing, which yielded 176.2 million pairs of 151-nucleotide reads. After removal of ribosomal and host reads, 677,019 PPV read pairs produced a nearly complete genome of 9,775 nucleotides (isolate AR-Spc1) with a mean depth of 18,776-fold. The coat protein sequence obtained from this plant in 2019 was identical to the new genome, showing that the same strain D isolate has persisted in the plant since its detection in 2018. Sixteen positions carried two alleles at frequencies of about 50 %, consistent with a mixed infection by two closely related variants. Maximum-likelihood analysis with 342 strain D genomes from 18 countries placed AR-Spc1 next to a Spanish isolate from Japanese plum (99.3 % nucleotide identity), within a well-supported clade that also includes the isolates from North America, Chile and Japan. No recombination was detected in AR-Spc1. This is the first nearly complete PPV genome from a host outside *Prunus* and the first from Argentina available in GenBank. *Spiraea* can therefore sustain a PPV-D infection for years inside a quarantine area, although its role in the aphid-borne spread of the virus has not been tested.

## Introduction

Plum pox virus (PPV; species *Potyvirus plumpoxi*, genus *Potyvirus*, family *Potyviridae*) causes sharka, the most damaging viral disease of stone fruits, with yield losses of up to 80–100 % in susceptible cultivars (García et al., 2014). Its positive-sense RNA genome of about 9.8 kb encodes a large polyprotein. PPV is transmitted non-persistently by aphids and over long distances through infected propagating material.

PPV isolates are grouped into ten strains: D, M, Rec, T, EA, C, CR, W, An and CV (James et al., 2013; Glasa et al., 2013; Chirkov et al., 2018). D and M are the most widespread. D accounts for the outbreaks reported in North and South America and in Japan. Complete genomes now allow the origin of introductions to be traced and recombination to be detected. More than 600 near-complete PPV genomes are available in GenBank, but almost all come from Europe, Asia and North America.

In Argentina, PPV was first detected in 2004 on apricot and Japanese plum in San Juan (Dal Zotto et al., 2006) and later in European plum (*Prunus domestica* ‘D’Agen’) orchards at Rama Caída, San Rafael, Mendoza (Piglionico, 2023). The National Plant Protection Organization (SENASA) established quarantine areas, with eradication of infected trees and nursery controls. Argentine isolates have been typed as PPV-D, but only partial coat protein (CP) sequences are available in GenBank (Dal Zotto et al., 2014; Piglionico et al., 2021). No complete PPV genome from Argentina is available in GenBank, and only one from South America (Chile, OR538730).

Despite these measures, sharka is still spreading within the San Rafael quarantine area. In D’Agen orchards there, PPV incidence rose from 12.6 % in 2018 to 25.8 % in 2022 with aggregated foci, whereas no infection was found in orchards outside it (Piglionico, 2023). *Myzus persicae* is the dominant aphid in stone-fruit orchards of the Cuyo quarantine areas (Mazzitelli et al., 2023) and transmitted the local PPV-D isolate experimentally, although at low rates (Piglionico, 2023). Hosts outside the orchards may therefore contribute to the local spread of the virus.

PPV hosts are almost exclusively *Prunus* species. In spring 2018 we detected PPV in an ornamental *Spiraea cantoniensis* Lour. ‘Lanceata’ (“Bridal Crown”, Rosaceae) in a garden at Rama Caída, within the San Rafael quarantine area. Infection was confirmed by DAS-ELISA, GF-305 indexing, RT-PCR and strain typing as PPV-D. It was the first report of natural PPV infection of a woody host outside *Prunus* (Piglionico et al., 2021). That study sequenced only a 243-bp CP fragment, of which 238 nt were deposited (MN587037), and called for the full genome to establish phylogenetic relationships with isolates worldwide.

Here we sequenced the total RNA of the same *Spiraea* plant by high-throughput sequencing (HTS). We hypothesized that the plant carries a persistent infection by the PPV-D lineage established in the Cuyo quarantine area since 2004–2006, and therefore acts as a long-term reservoir of that lineage. To test it, we obtained the genome of the *Spiraea* isolate, compared it with the CP sequence obtained from the same plant in 2019 and with the partial sequences of the Argentine *Prunus* isolates from San Juan and Mendoza, characterized its intra-host diversity, and placed it within the global diversity of PPV-D to infer the origin of the Argentine introduction.

## Materials and methods

### Plant material and sequencing

Symptomatic leaves were collected on 18 March 2026 from the *Spiraea cantoniensis* ‘Lanceata’ plant in which PPV was first detected in 2018 (Piglionico et al., 2021), at Rama Caída, San Rafael, Mendoza (Fig. 1). The PPV isolate from this plant is designated AR-Spc1 (Argentina, *S. cantoniensis*, isolate 1). The plant, reported as *Spiraea* sp. in 2021, was identified as *S. cantoniensis* Lour. ‘Lanceata’ by its morphology; it is the cultivar commonly grown as an ornamental in Argentina under the name “corona de novia” (bridal crown). Its infection had been confirmed in 2018–2019 by DAS-ELISA, indexing on GF-305 peach seedlings and RT-PCR with primers P1/P2 (Wetzel et al., 1991) on RNA extracted by a modified Hughes and Galau (1988) method, and typed as PPV-D with primers P1/PD (Olmos et al., 1997) and P3D/P4b (Piglionico et al., 2021; Piglionico, 2023). For this study, symptomatic leaves were sent the day after collection to the Unidad de Genómica, Instituto de Biotecnología, CICVyA–CNIA, INTA (Hurlingham, Buenos Aires, Argentina), where total RNA was extracted with a commercial kit (Tiangen Biotech, Beijing, China). RNA concentration was measured with the Qubit RNA BR assay (179 ng µl^−1^) and integrity with a Fragment Analyzer (DNF-491 HS Total RNA kit; RQN 8.2). Ribosomal RNA was depleted with the RiboMinus Plant kit (Thermo Fisher Scientific), and the library was prepared with the TruSeq RNA v2 kit (Illumina; single 6-nt index CAGATC, TruSeq RNA Single Indexes Set A; library size 290 bp) and sequenced on an Illumina NovaSeq 6000 (2 × 151 bp). Integrity of the FASTQ files (gzip CRC, FASTQ structure and read pairing) was verified over all 176,210,816 read pairs, and read quality was assessed with FastQC v0.12.1.

**Fig. 1.**
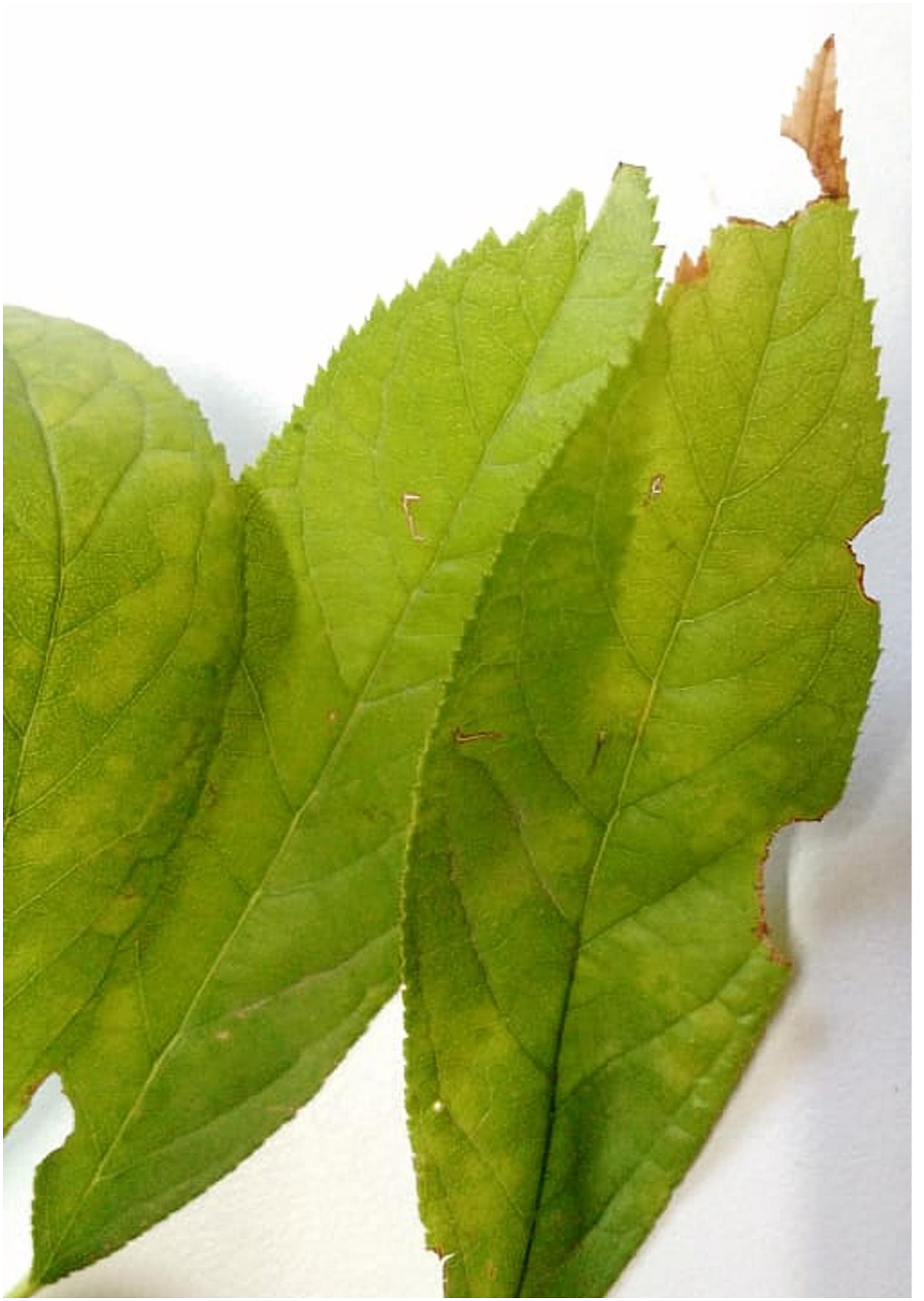
Leaves of a symptomatic shoot of the naturally infected *Spiraea cantoniensis* ‘Lanceata’ plant, showing chlorotic blotches and diffuse chlorotic rings associated with plum pox virus infection

### Read processing

All steps used BBTools v40.05 (Bushnell, 2026). Remaining adapters were removed with BBDuk, as were poly-G tails and read ends below Q10; reads shorter than 50 nt were discarded. Ribosomal RNA was removed with BBDuk against the default database of SortMeRNA smr_v6.0.2 (Kopylova et al., 2012), which combines SILVA SSU and LSU sequences of bacteria, archaea and eukaryotes (Quast et al., 2013) with Rfam 5S and 5.8S sequences, plus the Rfam families RF00001 (5S) and RF00002 (5.8S) (Kalvari et al., 2021).

Host reads were removed by mapping with BBMap against the *Spiraea chinensis* genome (GCA_054207095.1), the chloroplast genomes of *S. cantoniensis* (NC_085722.1) and *S*. × *vanhouttei* (NC_085724.1), and the mitochondrial genome of *S. microgyna* (PZ609848.1). Pairs were discarded when either mate mapped. The identity threshold was chosen on a 2-million-pair subset: lowering the minimum identity from 0.90 to 0.76 removed twice as many host pairs while retaining 14,115 of 14,120 PPV reads.

### PPV genome reconstruction

PPV reads were recruited with BBDuk against the 627 PPV reference genomes (see below). The reference genome sharing the most 31-mers with a subset of 200,000 read pairs was used as a starting point; it was identified with Seal (BBTools), discarding reads that matched several genomes equally. A consensus was then built iteratively with BBMap and ConsensusMaker until no further changes occurred. Positions with depth below 10× were masked with N, and terminal N runs were trimmed. As an independent check, reads were normalized to 100× (BBNorm) and assembled *de novo* with Tadpole. Contigs ≥ 300 nt were aligned to the consensus with MAFFT.

### Intra-host variants

Single-nucleotide variants and small indels with allele frequency ≥ 5 % were called with CallVariants (BBTools). Sites with a minor allele between 20 % and 80 % were considered mixed. They were written in the genome with IUPAC ambiguity codes, and a majority-rule version was also kept.

### Genome annotation and linkage of variants

The boundaries of the mature proteins were transferred from the PPV reference genome NC_001445 by global alignment of the two polyproteins (Needleman–Wunsch with affine gaps and BLOSUM62). The translated sequence was searched for the motifs associated with aphid transmission (KITC and PTK in HC-Pro, DAG in the CP) and for the G2A6 slippage motif that gives rise to P3N-PIPO. Linkage between nearby intra-host variants was assessed by counting the reads that contained each combination of alleles along a window spanning the sites, as an exact match of the window or of its reverse complement.

### Search for other viruses

Reads not assigned to PPV were normalized to 100× with BBNorm and assembled with Tadpole. Contigs ≥ 500 nt were compared with all viral proteins in RefSeq (release downloaded on 22 October 2026) with DIAMOND v2.2.8 blastx (e-value ≤ 10^−5^; Buchfink et al., 2021). Hits to giant DNA viruses, baculoviruses and other DNA viruses that involved cellular genes (e.g. Hsp70 or histones) were discarded. Reads of each remaining candidate were counted with Seal (BBTools) against the corresponding RefSeq genomes, after removal of their 3′ poly(A) tails.

### Reference dataset and strain assignment

All GenBank PPV sequences of 9,000–10,500 nt were downloaded on 21 October 2026 (653 records). Records were excluded when they were the RefSeq copy, laboratory constructs or UNVERIFIED entries, when they had more than 50 ambiguous bases or a polyprotein ORF shorter than 9,000 nt, or when they were identical to a sequence already included. This left 627 genomes. Strain was taken from the GenBank record when available (540 genomes). Otherwise it was assigned from the nearest labelled genome (p-distance on the MAFFT alignment) when that distance was ≤ 6 %, the largest nearest-neighbour distance observed within any labelled strain being 5.2 %. Isolates Tat-2 and Tat-4 were assigned to strain CV following Chirkov et al. (2018).

### Phylogenetic and recombination analyses

The *Spiraea* genome was aligned with MAFFT v7.526 (FFT-NS-2; Katoh & Standley, 2013) together with all 342 PPV-D genomes and 19 genomes of the other strains. A maximum-likelihood tree was inferred with IQ-TREE v3.1.4 (Wong et al., 2026). The substitution model was selected with ModelFinder (Kalyaanamoorthy et al., 2017), and branch support was estimated with 1,000 ultrafast bootstrap replicates (Hoang et al., 2018) and the SH-aLRT test (Guindon et al., 2010). Pairwise p-distances were computed from the alignment. The CP region of the genome was also compared with the four partial PPV sequences available from Argentina (DQ299537, DQ299538, MK174382 and MN587037).

Recombination was screened with RDP5 (Martin et al., 2021) on a reduced alignment of 165 genomes, with sequences treated as linear. The RDP (Martin & Rybicki, 2000), GENECONV (Padidam et al., 1999), MaxChi (Maynard Smith, 1992), Chimaera (Posada & Crandall, 2001) and 3Seq (Lam et al., 2018) methods were used to search for recombination signals, and BootScan (Martin et al., 2005) and SiScan (Gibbs et al., 2000) to check them; all other parameters were left at their default values. Events detected by at least three methods with a Bonferroni-corrected p < 0.05 were accepted. All command lines, parameters and scripts are given in Online Resource 3 and at Zenodo (https://doi.org/10.5281/zenodo.23573712).

### Use of artificial intelligence

The analysis scripts and a first draft of this manuscript were prepared with the assistance of a large language model (Claude, Anthropic). The authors checked all analyses, results and text and take full responsibility for the content.

## Results

### Sequencing output and read processing

Sequencing produced 176,210,816 read pairs (47.5 Gbp) with a median base quality of Q37; all files passed integrity checks. Ribosomal RNA, mostly of chloroplast origin, made up 79.9 % of the trimmed reads, and host reads a further 10.0 %, leaving 17,779,211 read pairs (10.1 % of the input) for virus discovery.

### PPV genome

PPV reads (677,019 pairs) made up 3.8 % of the non-host reads. The reference genome sharing the most k-mers with the reads was KJ849228 (isolate 3.30 RB/GF-IVIA, PPV-D, Japanese plum, Spain): 42,454 of 400,000 reads were assigned to it unambiguously, against 5,706 to the next genome. The iterative consensus converged after two rounds. It spans 9,775 nt, covering the complete polyprotein ORF and both UTRs, at a mean depth of 18,776× (range 33–34,317×); every position had a depth of at least 10×. Ten *de novo* contigs (332– 2,330 nt; 7,043 nt in total) matched the consensus except at seven positions in the 5′ UTR (positions 85–94).

These lay between two intra-host indels, and the contig carried the alternative variant there (see below).

### Genome organization

The polyprotein ORF (nt 136–9,558) encodes 3,140 amino acids, and the transferred cleavage sites delimit the ten mature proteins: P1 (308 aa), HC-Pro (458), P3 (350), 6K1 (52), CI (635), 6K2 (53), VPg (193), NIa-Pro (243), NIb (518) and CP (330) (Fig. 2). A G2A6 slippage motif at nt 2,895–2,902 precedes the PIPO ORF, which ends at nt 3,206. The motifs associated with aphid transmission are intact: KITC (aa 52–55) and PTK (aa 310–312) in HC-Pro, and DAG (aa 11–13) at the N terminus of the CP.

**Fig. 2.**
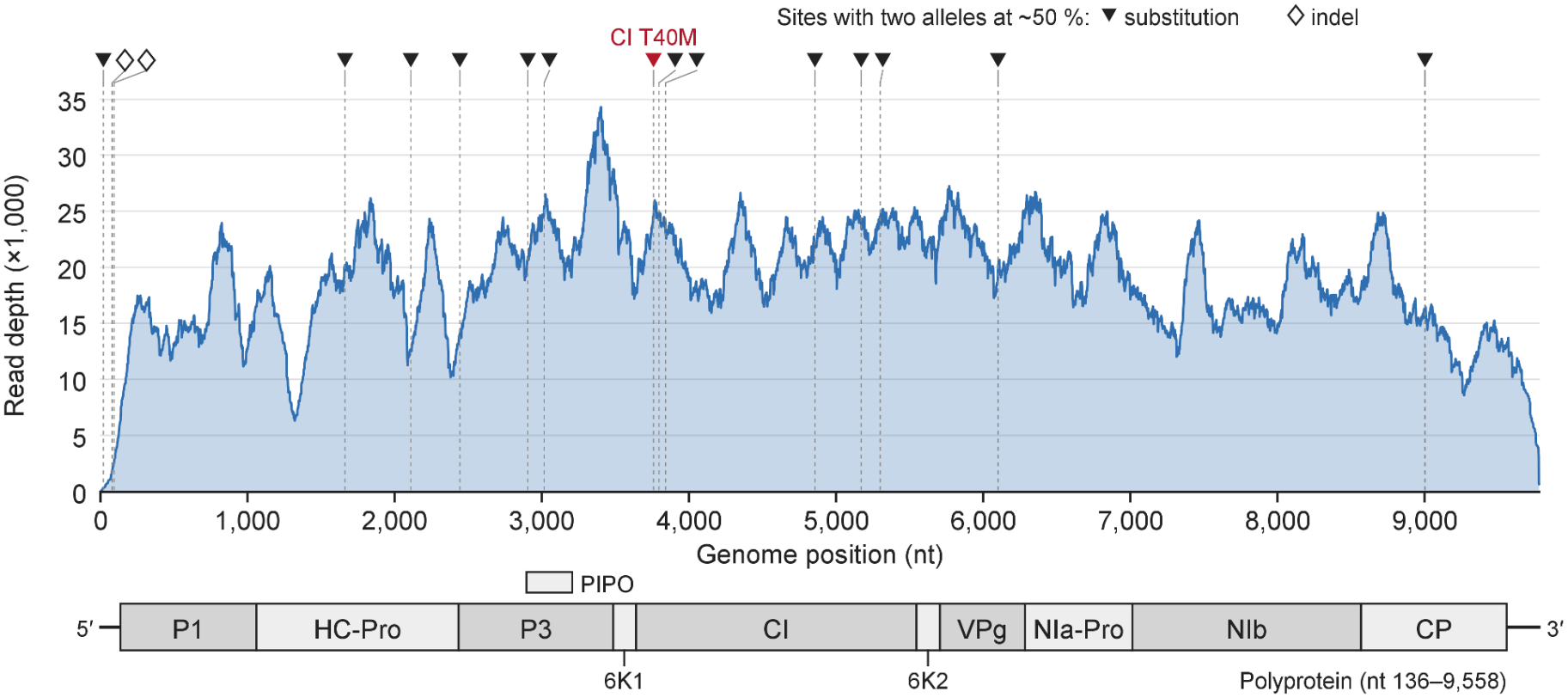
Read depth along the genome of the plum pox virus isolate from *Spiraea cantoniensis*. Triangles (substitutions) and diamonds (indels) mark the 16 positions with two alleles at about 50 %; markers that are close together are offset and joined by a line to their position. The only amino acid change, T40M in CI, is shown in red. The genome map shows the mature proteins of the polyprotein and the PIPO open reading frame

### Persistence in the same plant

The 238-nt CP sequence obtained from this plant in 2019 (MN587037) was identical to positions 9,328–9,565 of the 2026 genome. Together with the original detection in spring 2018, this shows that PPV has persisted in the same plant for more than seven years, with no change in the sequenced CP region between 2019 and 2026.

### Comparison with other Argentine isolates

The partial Argentine sequences cover the 3′ end of the genome, mainly the CP gene. Over these regions, the *Spiraea* genome shared 99.4 % nucleotide identity with isolate Rama Caída from *Prunus domestica* in Mendoza (MK174382; 6 differences in 962 nt), and 98.9 % and 99.1 % with two cDNA clones of a plum isolate from San Juan sequenced in 2005 (DQ299537 and DQ299538; 13 and 11 differences in about 1,209 nt). These values do not set the Argentine isolates apart: for each fragment, the *Spiraea* genome was not among the closest: several PPV-D genomes from other countries, mainly Japan, were closer (up to 99.5 %). The 3′ region is therefore too conserved to establish whether the *Spiraea* and *Prunus* isolates of Cuyo share a recent origin.

### Intra-host diversity

Sixteen sites carried two alleles at near-equal frequencies (alternative allele 0.46–0.55; Fig. 2): 14 single-nucleotide variants and two 1-nt indels in the 5′ UTR, the deletion of an A at positions 81–85 and the insertion of an A after position 94. Thirteen of the 14 substitutions were transitions, at positions 1,662–9,000 with depths of 12,055–23,345×; the remaining one, a transversion at position 20, had the lowest depth (210×).

No other variant reached a frequency of 5 %. Of the 13 substitutions in the polyprotein ORF, 12 were synonymous; the only amino acid change was T40M in CI, and the substitution at nt 3,015 also changes K to E in the PIPO frame (Online Resource 4). Reads spanning nearby sites carried the alleles in only two combinations in each of the three windows examined, and those two combinations accounted for 97.1–99.9 % of the reads (Online Resource 5). A third combination, carrying alleles of both variants, reached 2.7–2.9 % in two of the three windows; it may reflect recombination between the two variants or chimeras formed during library preparation. The near-equal frequencies suggest two closely related PPV-D variants co-infecting the plant rather than a mutant cloud around a single genotype.

### Phylogenetic placement

ModelFinder selected GTR+F+R4 under the Bayesian information criterion. In the maximum-likelihood tree, the *Spiraea* isolate grouped with its closest genome, the Spanish isolate 3.30 RB/GF-IVIA from Japanese plum (KJ849228), with maximal support (SH-aLRT 100 %, UFBoot 100 %; Fig. 3). This pair belonged to a well-supported clade of 258 genomes (SH-aLRT 99.6 %, UFBoot 100 %) that also included all genomes from Japan (213), Canada (12) and Chile (1), 23 of the 27 from the USA, single genomes from Bulgaria, France and the United Kingdom, and four of unknown origin. Relationships within this clade were poorly resolved: the 256 genomes other than the pair did not form a supported group (SH-aLRT 0 %, UFBoot 31 %). RDP5 detected 13 recombination events supported by at least three of the seven methods. Their recombinants were genomes of the M, T, Rec, W and C strains, a Russian sour cherry isolate without an assigned strain, and four Turkish PPV-D genomes. None of these events had the *Spiraea* isolate as the recombinant; AR-Spc1 appeared only as one of many PPV-D genomes listed as possible parents of events detected in other isolates.

**Fig. 3.**
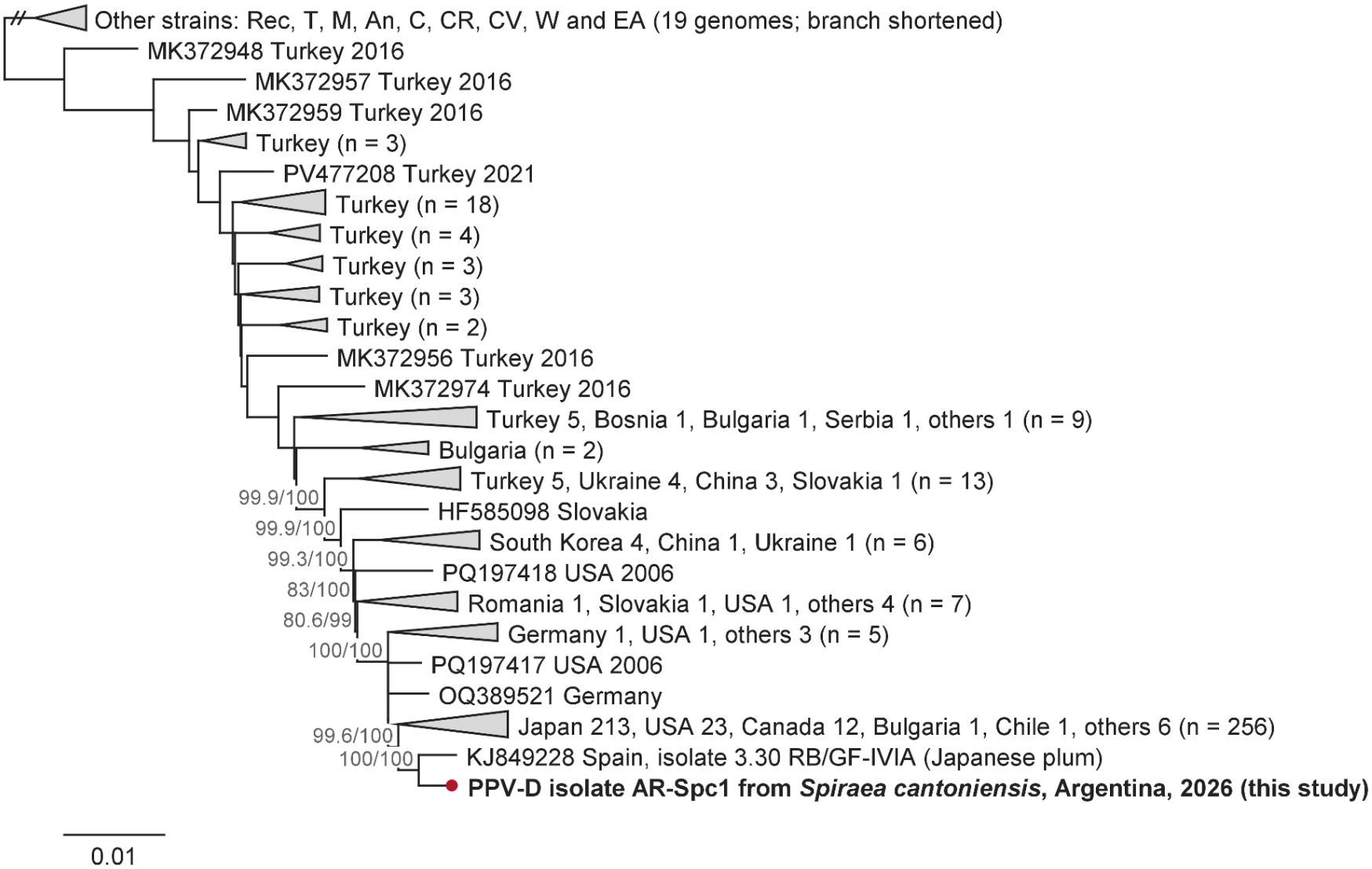
Maximum-likelihood tree (GTR+F+R4) of 342 genomes of plum pox virus strain D and isolate AR-Spc1 from *Spiraea cantoniensis* (red dot), rooted with strain El Amar. Clades that do not contain the Argentine isolate are collapsed and labelled with the countries of origin of their genomes; the 19 genomes of the other strains are collapsed and their branch shortened. Numbers at nodes are Shimodaira–Hasegawa-like approximate likelihood ratio test / ultrafast bootstrap support (%), shown when ≥ 80/95. Scale bar, substitutions per site

### Other viruses

Of the 4,501 contigs ≥ 500 nt assembled from the reads not assigned to PPV, 221 had a viral best hit, almost all of them to cellular genes shared with giant DNA viruses. Two groups remained. Three contigs (533–844 nt) matched apricot pseudo-chlorotic leaf spot virus (APCLSV; *Trichovirus armeniacae*) at 76.5–96.0 % amino acid identity, and 236 reads matched its genome, about 5,700 times fewer than those of PPV; no reads matched apple chlorotic leaf spot virus or peach chlorotic leaf spot virus. Contigs related to three ourmia-like viruses of fungi and oomycetes (57.6–96.8 % identity in the RNA-dependent RNA polymerase) were supported by 18–288 reads.

## Discussion

We report the first nearly complete PPV genome from a natural host outside *Prunus*, and the first from Argentina available in GenBank. It provides the sequence that the 2021 report identified as necessary to place the *Spiraea* isolate among PPV isolates worldwide (Piglionico et al., 2021).

### A long-lived reservoir

The 2026 genome is identical to the CP sequence obtained from the same plant in 2019. PPV therefore persisted in this *Spiraea* plant for more than seven years, with no apparent loss of the plant, inside an area under official control. Ornamental shrubs are not covered by surveys focused on stone-fruit orchards and nurseries. A persistently infected ornamental may therefore hold inoculum outside those controls. The plant grows within the quarantine area where PPV incidence in plum orchards doubled between 2018 and 2022 (Piglionico, 2023), so it may both receive inoculum from that epidemic and contribute to it. *Aphis spiraecola*, the spirea aphid, colonizes *Spiraea* and is among the most efficient PPV vectors in transmission experiments (Labonne et al., 1995; Gildow et al., 2004). During its diagnosis, PPV from this plant was transmitted by chip-budding to all six GF-305 peach seedlings inoculated, which developed leaf distortion and vein clearing within two months and tested positive for PPV-D by DAS-ELISA and RT-PCR (Piglionico et al., 2021; Piglionico, 2023). The isolate is therefore infectious to *Prunus*. The *Spiraea* isolate retains the HC-Pro (KITC, PTK) and CP (DAG) motifs needed for aphid transmission of potyviruses (Atreya et al., 1990; Blanc et al., 1998), so it is potentially aphid-transmissible. Whether aphids can acquire PPV from *Spiraea* and transmit it to *Prunus* remains to be tested.

### Mixed infection

The 16 sites with near-equal allele frequencies point to two closely related PPV-D variants in the plant. They may come from repeated aphid inoculations from different sources or from divergence of a single introduction over the years. Reads spanning nearby sites carried the alleles in only two combinations, which indicates two predominant genotypes rather than a swarm of mutants around one, and 12 of the 13 coding differences between them were synonymous, as expected under purifying selection. Short reads cannot link sites farther apart than a read pair, however, so the two full-length genotypes could not be reconstructed. Long-read sequencing or cloning of RT-PCR amplicons would resolve the two variants. Bulk sequencing of an infected host can therefore hide more than one genotype, which matters for tracing the source of infection.

### Other viruses

APCLSV has so far been reported only from a few *Prunus* species (Liberti et al., 2005), so the detection of APCLSV-related sequences in *Spiraea* is noteworthy. Its reads were about 5,700 times less abundant than those of PPV, and testing the plant by a specific RT-PCR was outside the scope of this study, so the detection remains unconfirmed and we do not describe the plant as infected. Whether *Spiraea* is a host of APCLSV deserves a survey of its own. The ourmia-like viruses most likely come from fungi or oomycetes on the leaf surface.

### Origin of the Argentine PPV

The *Spiraea* isolate belongs to a well-supported PPV-D clade that also contains the isolates from North America, Chile and Japan, and its closest relative is a Spanish isolate. RDP5 detected no recombination in AR-Spc1, so its placement in the tree is not an artefact of a mosaic genome. Because relationships within the clade are unresolved, the tree cannot show whether the Argentine and Chilean isolates share a more recent source than either does with the Spanish or North American isolates. PPV emerged in Eurasia, and the PPV-D populations established on other continents derive from separate introductions from Europe (Hajizadeh et al., 2019; Palmisano et al., 2025). In North America, PPV was detected in Pennsylvania in 1999 (Levy et al., 2000), where the isolates formed two clades, which suggests more than one introduction (Schneider et al., 2011); the Japanese isolates are very homogeneous (Maejima et al., 2011). The Argentine isolate most likely also derives from European propagating material. The closest genome was the Spanish isolate 3.30 RB/GF-IVIA (KJ849228; 99.30 % identity, 68 differences), followed by isolates from Japan, the United Kingdom and Canada (99.21–99.29 %). No published genome is closer than about 0.7 %, which suggests that the direct source of the Argentine isolate is not among the sequenced genomes. The partial sequences from *Prunus* in Argentina are too conserved to test whether the *Spiraea* and orchard isolates derive from a single introduction. In Chile, all characterized isolates belong to PPV-D, and their CP sequences group with isolates from central Germany and Poland (Reyes et al., 2003; Fiore et al., 2010).

### Limitations

The 5′ and 3′ termini were not confirmed by RACE. Despite rRNA depletion, most reads (79.9 %) were ribosomal, which reduced the depth available for other viruses present at low titre. Phylogenetic inference relies on public genomes, and 213 of the 342 PPV-D genomes come from Japan. Index cross-talk on the patterned flow cell, which typically affects 0.1–2 % of reads, is unlikely to explain alternative alleles at about 50 % with depths above 12,000×. PPV made up 3.8 % of the non-host reads, so a second PPV genotype at 50 % would require another sample in the run with much more PPV than this one. A genome of the local PPV-D isolate from D’Agen plum, maintained on GF-305 at EEA Junín (Piglionico, 2023), would test whether *Spiraea* and *Prunus* carry the same lineage and whether host-associated changes occur.

### Implications

*Spiraea* should be included in PPV surveys and in the certification of ornamental nursery stock in and around the quarantine areas. More than 80 *Spiraea* species are traded as ornamentals worldwide, so other PPV-affected regions should consider them as well.

## Supporting information

Online Resources 1, 2, 4 and 5

## Abbreviations

CP: coat protein
HTS: high-throughput sequencing
ML: maximum likelihood
nt: nucleotide(s)
ORF: open reading frame
PPV: plum pox virus
rRNA: ribosomal RNA
SH-aLRT: Shimodaira–Hasegawa-like approximate likelihood ratio test
UFBoot: ultrafast bootstrap
UTR: untranslated region

## Statements and Declarations

### Data availability

Raw reads are available in the NCBI Sequence Read Archive (BioProject PRJNA1549277, BioSample SAMN64384573, run SRR41330612) and the plum pox virus genome in GenBank (accession number QB261313). The full alignment and the maximum-likelihood tree are deposited in Zenodo (https://doi.org/10.5281/zenodo.23573712). The genome sequence (Online Resource 1), the accession list and strain assignment of the 627 reference genomes (Online Resource 2), the analysis scripts (Online Resource 3; also at https://doi.org/10.5281/zenodo.23573712), the intra-host variants with their effects (Online Resource 4) and the read counts supporting the linkage of nearby variants (Online Resource 5) are provided as supplementary material.

