## Supplementary material for "High-throughput sequencing of a *Spiraea cantoniensis* plant naturally infected with plum pox virus: genome, intra-host diversity and phylogenetic relationships": Online Resources 1, 2, 4 and 5: README.txt

Online Resources for the preprint
"High-throughput sequencing of a Spiraea cantoniensis plant naturally infected with plum pox virus:
genome, intra-host diversity and phylogenetic relationships"
Piglionico D, Lucero V, Farrando R, Marini D

Files in this archive
  ESM_1.fasta  Online Resource 1. Genome sequence of plum pox virus isolate AR-Spc1 (GenBank QB261313):
               consensus with IUPAC codes at the sites with two alleles, and the majority-allele sequence.
  ESM_2.csv    Online Resource 2. Accession list and strain assignment of the 627 reference genomes.
  ESM_4.csv    Online Resource 4. Intra-host variants with their effects.
  ESM_5.csv    Online Resource 5. Read counts supporting the linkage of nearby variants.

Online Resource 3 (analysis scripts) is not included in this archive. The scripts are deposited in Zenodo
(https://doi.org/10.5281/zenodo.23573712) and are also available from the corresponding author on request.
